# Manogepix exhibits potent in vitro activity against *Cladophialophora bantiana*, a leading cause of primary cerebral phaeohyphomycosis

**DOI:** 10.64898/2026.12.20.775416

**Authors:** Sneha Vinayan, Nagarathna S, Umabala Pamidimukkala, Vinaykumar Hallur, Anjali Shetty, Diptanu Paul, Sukanya Sudhaharan, Rungmei S.K. Marak, Arghadip Samaddar

## Abstract

*Cladophialophora bantiana* is a leading cause of primary cerebral phaeohyphomycosis, an infection with high mortality and limited treatment options. Few studies have assessed newer antifungals against this neurotropic mold. We evaluated the *in vitro* activity of manogepix, olorofim and ibrexafungerp alongside nine established antifungals against 17 sequence-confirmed *C. bantiana* isolates from 17 distinct patients with brain abscesses at six Indian centers. A single laboratory used broth microdilution to determine minimum inhibitory concentrations (MICs) for seven agents and minimum effective concentrations (MECs) for five. Manogepix had the lowest MEC for every isolate, with MEC_50_ and MEC_90_ values of 0.03 and 0.06 µg/mL, respectively. In paired comparisons, manogepix MECs were a median of six twofold dilutions below those of ibrexafungerp and eight below those of each echinocandin. Ibrexafungerp MECs ranged from 1 to 2 µg/mL, compared with 4 to 8 µg/mL for each echinocandin. Olorofim MICs were ≥8 µg/mL for 14 isolates (82.4%) and 2 µg/mL for the remaining three. Posaconazole had the lowest MIC_90_ (0.06 µg/mL). Although numerically identical, the manogepix MEC_90_ and posaconazole MIC_90_ reflect different biological endpoints and do not imply equivalent potency. The consistently low manogepix MECs warrant further evaluation of its prodrug, fosmanogepix, for *C. bantiana* brain abscesses.

## INTRODUCTION

*Cladophialophora bantiana* is a neurotropic dematiaceous mold and the most frequently reported cause of primary cerebral phaeohyphomycosis [1]. In a systematic review of 120 cases of cerebral *C. bantiana* infection, 97.5% of patients had brain abscesses and 58.3% were considered immunocompetent. Overall mortality was 65% [2]. India accounted for half of the 124 culture-confirmed *C. bantiana* brain abscesses documented in a separate international review [3].

Management generally combines systemic antifungal therapy with neurosurgical excision or drainage when feasible [4]. The optimal drug regimen remains uncertain [3,4]. Among 15 patients with central nervous system (CNS) involvement in a French retrospective cohort, treatment with liposomal amphotericin B, posaconazole and flucytosine for at least two weeks was associated with higher nine-month survival [5]. Posaconazole and itraconazole have shown low minimum inhibitory concentrations (MICs) against *C. bantiana* [6,7]. The clinical relevance of a low MIC, however, depends in part on the drug concentration achieved within the abscess [8].

Among newer non-azole antifungals, olorofim and manogepix are of particular interest for cerebral infections because both reach brain tissue in animal models [9]. Olorofim, an orotomide, inhibits fungal dihydroorotate dehydrogenase, blocking de novo pyrimidine synthesis [10]. Manogepix, the active moiety of fosmanogepix, inhibits Gwt1, an acyltransferase required for glycosylphosphatidylinositol anchor biosynthesis [11,12].

Few studies have assessed the activity of these agents against *C. bantiana*. Vitale et al. found olorofim MICs above 16 µg/mL for all three *C. bantiana* isolates in a survey of melanised fungi [13]. In a conference abstract, Spettel et al. reported a high olorofim MIC and a low manogepix MIC for a single cerebral isolate [14]. Taman et al. reported the use of fosmanogepix alongside surgery and other antifungals in a patient with a *C. bantiana* brain abscess [15].

Echinocandins show limited in vitro activity against *C. bantiana* [6,7]. Whether this extends to ibrexafungerp, a structurally distinct triterpenoid that also inhibits β-(1,3)-D-glucan synthase, remains unclear [12]. Animal studies suggest limited CNS penetration of ibrexafungerp [9].

We evaluated the in vitro activity of olorofim, manogepix and ibrexafungerp alongside nine established antifungals against archived *C. bantiana* isolates from human brain abscesses.

## MATERIALS AND METHODS

### Isolate collection and identification

The study included one archived isolate of *C. bantiana* from each of 17 distinct patients with a brain abscess. The isolates were collected at six Indian centres between 2022 and 2026 (Table 1). All isolates were handled under biosafety level 2 (BSL-2) containment conditions with appropriate personal protective equipment, in accordance with the recommendations of the US Centers for Disease Control and Prevention (CDC) [16]. The isolates were cultured on potato dextrose agar supplemented with 0.02% chloramphenicol at 25°C for 7 days. Colony characteristics and microscopic morphology were assessed to verify culture purity and viability. Species-level identity was confirmed by sequencing the internal transcribed spacer (ITS) region of ribosomal DNA, as previously described [17]. Table 1 lists the GenBank accession numbers for the ITS sequences.

**Table 1.**
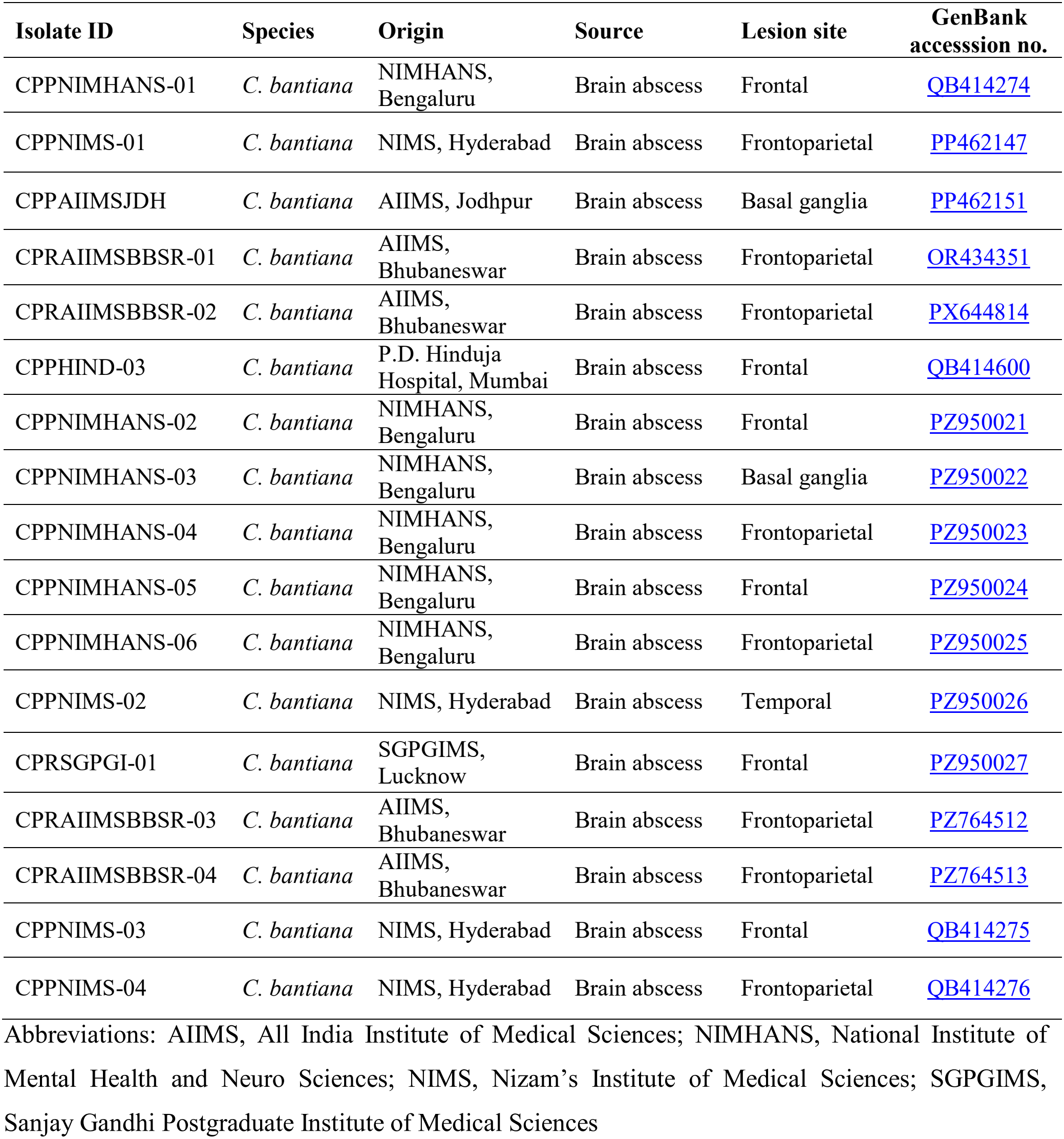
*Cladophialophora bantiana* isolates included in the study.

| **Isolate ID** | **Species** | **Origin** | **Source** | **Lesion site** | **GenBank accesssion no.** |
|---|---|---|---|---|---|
| CPPNIMHANS-01 | *C. bantiana* | NIMHANS, Bengaluru | Brain abscess | Frontal | QB414274 |
| CPPNIMS-01 | *C. bantiana* | NIMS, Hyderabad | Brain abscess | Frontoparietal | PP462147 |
| CPPAIIMSJDH | *C. bantiana* | AIIMS, Jodhpur | Brain abscess | Basal ganglia | PP462151 |
| CPRAIIMSBBSR-01 | *C. bantiana* | AIIMS, Bhubaneswar | Brain abscess | Frontoparietal | OR434351 |
| CPRAIIMSBBSR-02 | *C. bantiana* | AIIMS, Bhubaneswar | Brain abscess | Frontoparietal | PX644814 |
| CPPHIND-03 | *C. bantiana* | P.D. Hinduja Hospital, Mumbai | Brain abscess | Frontal | QB414600 |
| CPPNIMHANS-02 | *C. bantiana* | NIMHANS, Bengaluru | Brain abscess | Frontal | PZ950021 |
| CPPNIMHANS-03 | *C. bantiana* | NIMHANS, Bengaluru | Brain abscess | Basal ganglia | PZ950022 |
| CPPNIMHANS-04 | *C. bantiana* | NIMHANS, Bengaluru | Brain abscess | Frontoparietal | PZ950023 |
| CPPNIMHANS-05 | *C. bantiana* | NIMHANS, Bengaluru | Brain abscess | Frontal | PZ950024 |
| CPPNIMHANS-06 | *C. bantiana* | NIMHANS, Bengaluru | Brain abscess | Frontoparietal | PZ950025 |
| CPPNIMS-02 | *C. bantiana* | NIMS, Hyderabad | Brain abscess | Temporal | PZ950026 |
| CPRSGPGI-01 | *C. bantiana* | SGPGIMS, Lucknow | Brain abscess | Frontal | PZ950027 |
| CPRAIIMSBBSR-03 | *C. bantiana* | AIIMS, Bhubaneswar | Brain abscess | Frontoparietal | PZ764512 |
| CPRAIIMSBBSR-04 | *C. bantiana* | AIIMS, Bhubaneswar | Brain abscess | Frontoparietal | PZ764513 |
| CPPNIMS-03 | *C. bantiana* | NIMS, Hyderabad | Brain abscess | Frontal | QB414275 |
| CPPNIMS-04 | *C. bantiana* | NIMS, Hyderabad | Brain abscess | Frontoparietal | QB414276 |

Abbreviations: AIIMS, All India Institute of Medical Sciences; NIMHANS, National Institute of Mental Health and Neuro Sciences; NIMS, Nizam’s Institute of Medical Sciences; SGPGIMS, Sanjay Gandhi Postgraduate Institute of Medical Sciences

### Antifungal susceptibility testing

The Neuromicrobiology Laboratory at the National Institute of Mental Health and Neuro Sciences (NIMHANS), Bengaluru, performed antifungal susceptibility testing (AFST) for all isolates using the broth microdilution method in accordance with the Clinical and Laboratory Standards Institute (CLSI) M38 standard (3rd edition) [18]. Assays were conducted in sterile, round-bottomed, 96-well polystyrene microtiter plates (Genaxy Scientific Pvt. Ltd., Solan, India). The test medium comprised RPMI 1640 supplemented with L-glutamine, devoid of sodium bicarbonate and buffered to pH 7.0 with 0.165 M morpholinepropanesulfonic acid (MOPS) (HiMedia Laboratories Pvt. Ltd., Mumbai, India). Conidial suspensions were prepared by washing the surface of each culture slant with 1 mL of sterile 0.85% saline containing 10 µL of Tween 20. Colonies were gently dislodged using the tip of a transfer pipette, and the resulting suspension was aspirated into a sterile tube. Following sedimentation of heavier particles for 3–5 min, the homogeneous upper fraction was transferred to a fresh sterile tube and mixed for 15 s. The optical density of the conidial suspension was adjusted spectrophotometrically to 0.15–0.17 at 530 nm. The suspension was subsequently diluted 1:50 in RPMI 1640 in a sterile reagent reservoir to obtain a final working inoculum of 0.4–5 × 10□ CFU/mL in the wells.

A panel of 12 antifungal agents was evaluated, comprising amphotericin B (AmB), voriconazole (VRC), posaconazole (PSC), isavuconazole (ISA), itraconazole (ITR), flucytosine (5-FC), caspofungin (CAS), micafungin (MFG) and anidulafungin (AFG) (Sigma-Aldrich, Germany), together with three novel antifungal agents, olorofim (OLO), ibrexafungerp (IBX) and manogepix (MGX) (MedChemExpress, NJ, USA). Stock solutions of all antifungal agents were prepared in 100% dimethyl sulfoxide (DMSO). The concentration ranges evaluated were 0.016–16 µg/mL for AmB, VRC, PSC, ISA, ITR and IBX, 0.06–64 µg/mL for 5-FC, 0.008–8 µg/mL for CAS, MFG, AFG and OLO, and 0.002–2 µg/mL for MGX. *Candida krusei* ATCC 6258, *Aspergillus fumigatus* ATCC MYA-3626 and *Candida parapsilosis* ATCC 22019 were included as quality control strains on each day of testing. Each isolate–agent combination was tested in triplicate on separate days.

The MIC was defined as the lowest concentration resulting in complete inhibition of visible fungal growth for AmB, VRC, PSC, ISA, ITR and OLO, and a ≥50% reduction in growth for 5-FC, relative to the drug-free growth control. MICs were determined visually after 72 h of incubation at 35 °C. Incubation was extended to 96 h when no growth was evident in the control well at 72 h. For CAS, MFG, AFG, IBX and MGX, the minimum effective concentration (MEC) was defined as the lowest concentration associated with the formation of abnormal clusters of short, branched hyphae, in contrast to the long, unbranched hyphae observed in the drug-free growth control. MECs were determined microscopically after 48 h of incubation at 35 °C, with incubation extended to 72 h in the absence of growth in the control well at 48 h.

### Statistical analysis

The collection records and AFST results were matched by isolate identifier. Each isolate represented a distinct patient and was the independent unit of analysis. The dataset contained one endpoint for each isolate–agent combination, with no missing values. Replicates did not contribute additional observations. The MICs and minimum effective concentrations (MECs) were summarized separately and the reported inequality signs were retained.

For each agent, the range, modal category, geometric mean and empirical 50^th^ and 90^th^ percentiles were calculated. The nearest-rank method without interpolation was used, corresponding to the ninth and sixteenth ordered observations for 17 isolates. The exact two-sided 95% confidence intervals (CIs) were calculated for proportions using the Clopper–Pearson method. For geometric means, substituting the reporting limits for censored values yielded a lower bound for OLO and an upper bound for MGX. In a sensitivity analysis, each censored value was assigned a concentration one twofold dilution beyond its reporting limit.

Consecutive integers were assigned to adjacent nominal twofold dilutions, treating 0.016, 0.03, 0.06 and 0.125 µg/mL as consecutive levels. Within each isolate, the comparator position was subtracted from the focal drug position. We compared OLO with the six other MIC agents, MGX with the four other MEC agents and IBX with the three echinocandins. Two-sided exact sign tests assessed whether positive and negative differences were equally likely among non-tied pairs. Holm’s correction was applied across the 13 comparisons.

For censored observations, the lower and upper bounds were propagated through subtraction and ordered the resulting limits separately. The ninth ordered lower and upper limits bounded the sample median. The fifth ordered lower limit and thirteenth ordered upper limit defined a conservative pointwise 95% CI by binomial inversion (95.1% coverage for continuous, uncensored differences). We recalculated the 50^th^ and 90^th^ percentiles after omitting each collection center in turn.

Spearman rank correlations were calculated for the 30 distinct agent pairs involving OLO, MGX or IBX. Tied categories, including observations at the same reporting limit, received average ranks. Conditional on the observed category counts, the two-sided exact permutation P value was the proportion of rearrangements for which the absolute correlation was at least as large as the absolute observed correlation. The Benjamini–Hochberg procedure was applied across all 30 tests to control the false discovery rate at 5%.

The analysis used Python 3.12, NumPy 2.3 and SciPy 1.17. The available dataset contained final endpoints only and did not permit assessment of variability among replicates.

### Biosafety approval and consent for publication

The Institutional Biosafety Committee of NIMHANS approved the handling of *Cladophialophora bantiana* under BSL-2 containment (approval no. NIMHANS/DO/IBSC MEETING/NOVEMBER 2023, dated 15 December 2023), in accordance with the US CDC guidelines [16]. This manuscript contains no patient information requiring consent for publication.

## RESULTS

### Isolate characteristics

Of the 17 *C. bantiana* isolates, six came from Bengaluru, four each from Hyderabad and Bhubaneswar and one each from Mumbai, Lucknow and Jodhpur (Table 1 and Supplementary Fig. S1). Eight abscesses were frontoparietal (47.1%), six were frontal (35.3%), two involved the basal ganglia (11.8%) and one involved the temporal lobe (5.9%). The 204 recorded endpoints comprised 119 MICs for seven agents and 85 MECs for five agents (Supplementary Table S1 and Supplementary Fig. S1).

### In vitro activity of olorofim, manogepix and ibrexafungerp

Fourteen isolates had an OLO MIC of ≥8 µg/mL (82.4%, exact 95% CI 56.6–96.2%). The other three had an MIC of 2 µg/mL. Both the MIC_50_ and MIC_90_ were therefore ≥8 µg/mL (Table 2 and Fig. 1a).

**Fig. 1.**
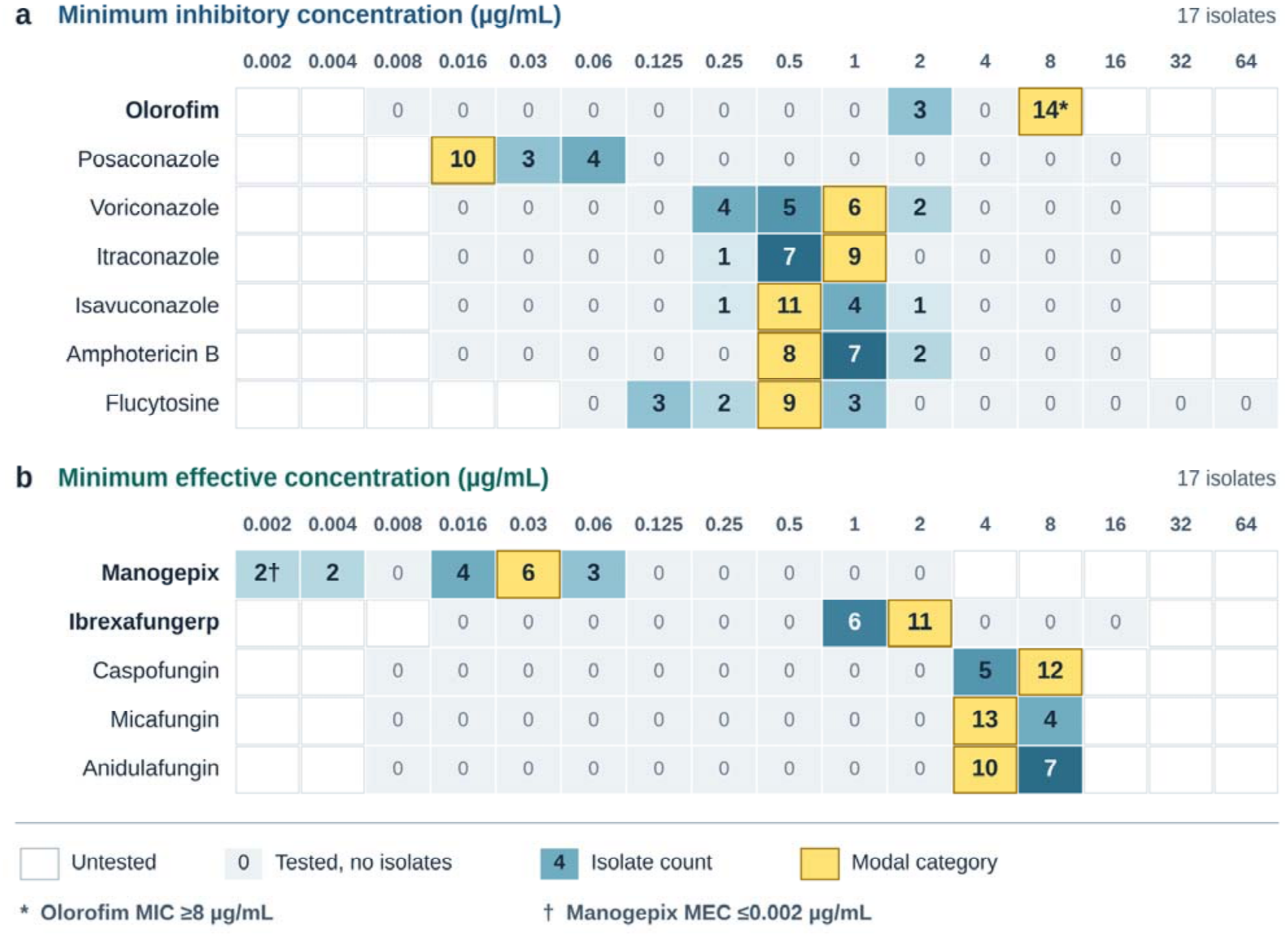
Antifungal endpoint distributions in 17 *C. bantiana* isolates. **a**, Minimum inhibitory concentrations (MICs) of olorofim and six comparators. **b**, Minimum effective concentrations (MECs) of manogepix, ibrexafungerp and three echinocandins. Each cell gives the number of isolates with the indicated endpoint. Blank cells denote untested concentrations. A zero denotes a tested concentration at which no isolate had its endpoint. Yellow cells mark the modal category for each drug. Darker blue shading indicates higher counts in the remaining categories. The asterisk indicates 14 olorofim MICs reported as ≥8 µg/mL. The dagger indicates two manogepix MECs reported as ≤0.002 µg/mL. The corresponding cells group observations at their reporting limits.

**Table 2.** Antifungal susceptibility of 17 brain abscess isolates of *C. bantiana*.

| **a. Minimum inhibitory concentrations (MICs)** |  |  |  |  |  |  |  |
| **Agent** | **Tested range** | **Observed range** | **Mode** | **Isolates at mode, *n* (%)** | **MIC<sub>50</sub>** | **MIC<sub>90</sub>** | **GM** |
|---|---|---|---|---|---|---|---|
| Olorofim | 0.008–8 | 2 to ≥8 | ≥8 | 14 (82.4) | ≥8 | ≥8 | ≥6.26 |
| Posaconazole | 0.016–16 | 0.016–0.06 | 0.016 | 10 (58.8) | 0.016 | 0.06 | 0.0244 |
| Voriconazole | 0.016–16 | 0.25–2 | 1 | 6 (35.3) | 0.5 | 2 | 0.639 |
| Itraconazole | 0.016–16 | 0.25–1 | 1 | 9 (52.9) | 1 | 1 | 0.693 |
| Isavuconazole | 0.016–16 | 0.25–2 | 0.5 | 11 (64.7) | 0.5 | 1 | 0.613 |
| Amphotericin B | 0.016–16 | 0.5–2 | 0.5 | 8 (47.1) | 1 | 2 | 0.783 |
| Flucytosine | 0.06–64 | 0.125–1 | 0.5 | 9 (52.9) | 0.5 | 1 | 0.408 |
| **b. Minimum effective concentrations (MECs)** |  |  |  |  |  |  |  |
| **Agent** | **Tested range** | **Observed range** | **Mode** | **Isolates at mode, *n* (%)** | **MEC<sub>50</sub>** | **MEC<sub>90</sub>** | **GM** |
| Manogepix | 0.002–2 | ≤0.002–0.06 | 0.03 | 6 (35.3) | 0.03 | 0.06 | ≤0.0168 |
| Ibrexafungerp | 0.016–16 | 1–2 | 2 | 11 (64.7) | 2 | 2 | 1.57 |
| Caspofungin | 0.008–8 | 4–8 | 8 | 12 (70.6) | 8 | 8 | 6.52 |
| Micafungin | 0.008–8 | 4–8 | 4 | 13 (76.5) | 4 | 8 | 4.71 |
| Anidulafungin | 0.008–8 | 4–8 | 4 | 10 (58.8) | 4 | 8 | 5.32 |

Concentrations are in µg/mL. MIC50, MIC90, MEC50 and MEC90 denote the 50th and 90th percentiles of the respective endpoints. GM denotes the geometric mean. The mode is the most frequently reported concentration category. Percentages use all 17 isolates as the denominator.
Fourteen olorofim MICs were reported as ≥8 µg/mL and two manogepix MECs as ≤0.002 µg/mL. The GMs are therefore a lower bound for olorofim and an upper bound for manogepix. Values without inequality signs are shown as recorded.

The MGX MECs ranged from ≤0.002 to 0.06 µg/mL, with an MEC_50_ of 0.03 µg/mL and an MEC_90_ of 0.06 µg/mL. Fourteen isolates (82.4%, exact 95% CI 56.6–96.2%) had an MEC of 0.03 µg/mL or lower. The remaining three had MECs of 0.06 µg/mL (Table 2 and Fig. 1b).

The IBX MECs were 1 µg/mL for six isolates (35.3%) and 2 µg/mL for 11 (64.7%). Both the MEC_50_ and MEC_90_ were 2 µg/mL. (Table 2 and Fig. 1b). Supplementary Table S2 gives the frequency of each observed concentration category.

### Comparator antifungal agents

Among the seven agents assessed by MIC, PSC had the lowest MIC_50_ and MIC_90_ (0.016 and 0.06 µg/mL, respectively). Ten isolates (58.8%) had a PSC MIC of 0.016 µg/mL, the lowest concentration tested. The MIC_90_ was 1 µg/mL for ITR, ISA and 5-FC and 2 µg/mL for VRC and AmB. Echinocandin MECs ranged from 4 to 8 µg/mL. The MEC_50_ was 4 µg/mL for MFG and AFG and 8 µg/mL for CAS. The MEC_90_ was 8 µg/mL for all three echinocandins. Supplementary Fig. S1 shows the complete profiles for individual isolates.

### Pairwise comparisons of antifungal activity

OLO MICs exceeded all six comparator MICs in every isolate. Because 14 OLO MICs were ≥8 µg/mL, only lower bounds could be estimated for the median paired differences. The OLO MICs were a median of at least nine dilution steps higher than PSC MICs, at least four higher than ISA and 5-FC MICs, and at least three higher than VRZ, ITR and AmB MICs (Fig. 2a).

**Fig. 2.**
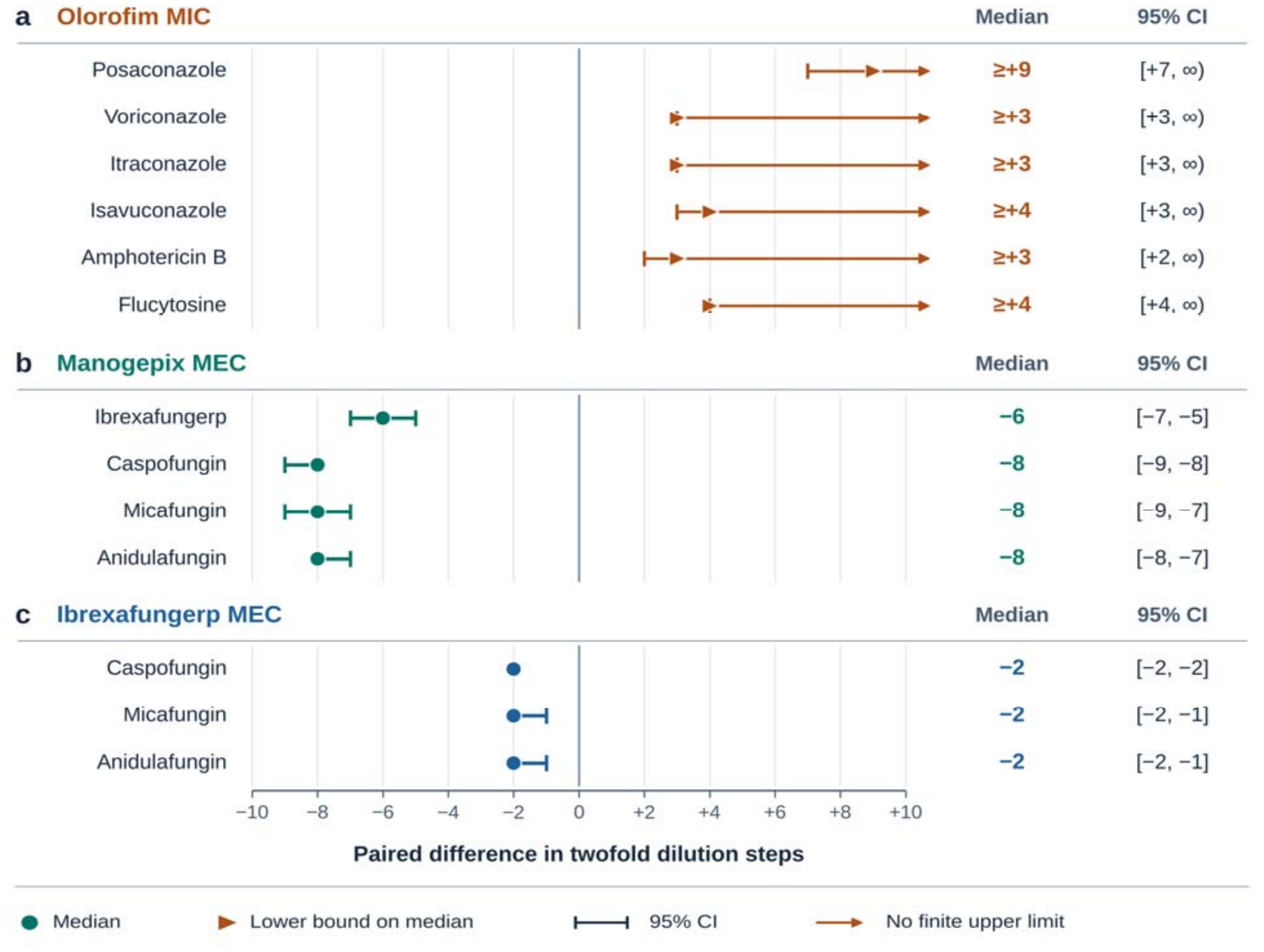
Within-isolate differences in twofold dilution steps. **a**, Olorofim MIC versus six comparator MICs. **b**, Manogepix MEC versus the MECs of ibrexafungerp and three echinocandins. **c**, Ibrexafungerp MEC versus the MECs of three echinocandins. Each comparison includes 17 *C. bantiana* isolates. The paired difference equals the dilution step for the drug in the panel heading minus the step for the comparator. The vertical line at zero marks equal concentrations. Circles show medians and triangles show lower bounds on medians. Horizontal lines show pointwise 95% CIs from ordered differences. Arrows indicate that the data cannot establish a finite upper confidence limit. The CI for ibrexafungerp versus caspofungin coincides with the median. All 17 differences had the same sign within each comparison. Two-sided exact sign tests gave *P* = 1.53 × 10^−5^ for each of the 13 comparisons (Holm-adjusted *P* = 1.98 × 10^−4^).

For every isolate, the MGX MEC was at least four twofold dilutions lower than the IBX MEC and at least six dilutions lower than the MEC of each echinocandin (Supplementary Fig. S1). The median paired difference between MGX and IBX was −6 dilution steps (95% CI −7 to −5). The median difference between MGX and each echinocandin was −8 steps, with 95% CIs of −9 to −8 for CAS, −9 to −7 for MFG and −8 to −7 for AFG (Fig. 2b).

The IBX MECs were lower than those of all three echinocandins in every isolate. The median difference was −2 dilution steps for each comparison, with a 95% CI of −2 to −1 for both MFG and AFG. For CAS, both confidence limits were −2 steps (Fig. 2c).

All 17 paired differences had the same sign within each of the 13 comparisons, with no ties (two-sided exact sign test, P = 1.53 × 10−5 and Holm-adjusted P = 1.98 × 10−4 for each comparison). Supplementary Table S3 summarizes the paired differences.

### Exploratory correlations between antifungal endpoints

The largest absolute rank correlation was between OLO MIC and MGX MEC (Spearman ρ = −0.537, exact P = 0.0397, adjusted P = 0.8977). The correlations were −0.234 for MGX and IBX MECs (exact P = 0.3806) and 0.304 for OLO MIC and IBX MEC (exact P = 0.5147). None of the 30 associations met the 5% false discovery rate criterion (Supplementary Fig. S2 and Supplementary Table S4).

### Sensitivity analyses

When we omitted each collection center in turn, the MGX MEC_50_ ranged from 0.016 to 0.03 µg/mL and the MEC_90_ from 0.03 to 0.06 µg/mL. Both percentiles remained ≥8 µg/mL for OLO and 2 µg/mL for IBX. Assigning censored values one dilution beyond their reporting limits yielded hypothetical geometric means of 11.1 µg/mL for OLO and 0.0155 µg/mL for MGX, compared with the respective bounds of ≥6.26 and ≤0.0168 µg/mL in the primary analysis (Supplementary Tables S5 and S6).

## DISCUSSION

To our knowledge, this is the first study to evaluate the in vitro activity of MGX, OLO and IBX in parallel against the same collection of *C. bantiana* isolates from human brain abscesses. MGX showed potent activity against all 17 isolates, with MEC_50_ and MEC_90_ values of 0.03 and 0.06 µg/mL, respectively. Even the highest MGX MEC was four twofold dilutions below the lowest IBX MEC and six below the lowest echinocandin MEC. In contrast, OLO exhibited limited activity, with MICs of ≥8 µg/mL in 82.4% of isolates.

Evidence regarding the activity of MGX against *C. bantiana* has hitherto been limited to a conference report by Spettel et al., who documented MICs of 0.032–0.064 µg/mL against a single cerebral isolate [14]. Our findings extend this observation to a larger clinical series, although differences in endpoint definitions preclude direct quantitative comparison. The modal MGX MEC of 0.03 µg/mL was similar to those reported for *Aspergillus* species (0.03–0.06 µg/mL) [19]. MGX inhibits the fungal enzyme Gwt1 (glycosylphosphatidylinositol-anchored cell wall transfer protein 1), blocking GPI-anchor maturation and disrupting cell wall integrity [11,12]. The observed hyphal abnormalities are consistent with this mechanism but do not establish loss of viability.

Across all 17 isolates, IBX MECs fell between those of MGX and the three echinocandins. IBX and the echinocandins inhibit β-(1,3)-D-glucan synthase [12]. Using the same morphological endpoint, we found that IBX MECs were a median of two dilution steps lower than those of each echinocandin. Poor brain penetration of IBX in animal studies [9] may limit the clinical relevance of this difference.

The OLO MIC exceeded all six comparator MICs in every isolate, including the three with the lowest OLO MIC (2 µg/mL). This finding is consistent with OLO MICs >16 µg/mL in three *C. bantiana* isolates [13] and >8 µg/mL in a single cerebral isolate [14]. These data indicate limited in vitro activity over the range tested but do not establish clinical resistance.

The inverse correlation between OLO MIC and MGX MEC warrants caution because censoring at ≥8 µg/mL left only two OLO MIC categories. Two of the three isolates with an OLO MIC of 2 µg/mL had the highest MGX MEC (0.06 µg/mL), compared with one of 14 in the ≥8 µg/mL category. None of the 30 correlations remained significant after adjustment for multiple testing.

The MGX MEC_90_ and PSC MIC_90_ were both 0.06 µg/mL. This numerical agreement does not imply equivalent activity. The MGX endpoint reflected altered hyphal morphology, whereas the PSC endpoint required complete inhibition of visible growth. The different inhibition threshold for 5-FC also limits comparisons with other MICs.

PSC had the lowest MIC_90_ among the azoles, and its MIC range (0.016–0.06 µg/mL) closely matched that in an earlier Indian series [7]. The ITR MIC_90_ in our study was 1 µg/mL, four twofold dilutions higher than that of PSC. Badali et al. reported an MIC_90_ of 0.125 µg/mL for both agents in 37 *C. bantiana* isolates [6]. Despite this in vitro activity, fungal clearance remains a challenge. In mice with cerebral *C. bantiana* infection, PSC prolonged survival and reduced brain fungal burden, yet viable fungi persisted after eight weeks of treatment [20].

Combination therapy and surgery complicate the interpretation of clinical outcomes. In the French cohort, the higher nine-month survival associated with triple therapy could not be attributed to any individual agent [5]. Taman et al. described a patient with a *C. bantiana* brain abscess who returned to neurological baseline after repeated resections, intracavitary amphotericin B and systemic therapy that included fosmanogepix, the prodrug of MGX [15]. The extent to which fosmanogepix contributed to recovery remains uncertain.

Whether MGX reaches adequate concentrations within a brain abscess is especially relevant when complete excision is not feasible. In rabbits with *Candida albicans* meningoencephalitis, MGX concentrations in brain tissue approached those in plasma despite negligible concentrations in cerebrospinal fluid [21]. Drug exposure within an encapsulated abscess may differ from that in either compartment. In a patient with cerebral phaeohyphomycosis due to *Rhinocladiella mackenziei*, PSC concentrations in two samples of abscess pus were 6% and 15% of the plasma concentration [8]. These ratios cannot be extrapolated to MGX but illustrate the importance of measuring drug exposure within the lesion.

This study included one sequence-confirmed *C. bantiana* isolate from each of 17 patients across six Indian centers. Testing all isolates against the same 12 agents in a single laboratory strengthened within-isolate comparisons but precluded assessment of interlaboratory reproducibility. The small sample size and uneven geographical representation limit generalizability. Each MIC_90_ or MEC_90_ corresponded to the second-highest of 17 observations, making these estimates sensitive to individual values. Because two MGX MECs were reported as ≤0.002 µg/mL, the calculated geometric mean represents an upper bound. This censoring did not affect the MEC_50_ or MEC_90_. Without linked treatment and outcome data, we could not relate these in vitro findings to clinical response.

Given the high mortality and limited treatment options for primary cerebral phaeohyphomycosis, the consistently low MGX MECs warrant further evaluation of its prodrug, fosmanogepix, for *C. bantiana* brain abscesses. Future studies should assess whether manogepix exposure at the site of infection, relative to the infecting isolate’s MEC, predicts clinical response or postoperative relapse.

## AUTHOR CONTRIBUTIONS

Conceptualization and study design: Arghadip Samaddar; Resources: Nagarathna S, Umabala Pamidimukkala, Vinaykumar Hallur, Anjali Shetty, and Rungmei S.K. Marak; Data curation: Arghadip Samaddar and Sneha Vinayan; Software: Arghadip Samaddar; Formal analysis: Arghadip Samaddar and Sneha Vinayan; Supervision: Arghadip Samaddar and Nagarathna S. Validation: Arghadip Samaddar, Nagarathna S, Umabala Pamidimukkala, Vinaykumar Hallur, Anjali Shetty, and Rungmei S.K. Marak; Visualization: Sneha Vinayan, Diptanu Paul, Sukanya Sudhaharan, and Arghadip Samaddar; Methodology: Sneha Vinayan and Arghadip Samaddar; Writing – original draft preparation: Arghadip Samaddar and Sneha Vinayan; Writing – review and editing: Nagarathna S, Umabala Pamidimukkala, Vinaykumar Hallur, Anjali Shetty, Diptanu Paul, Sukanya Sudhaharan, and Rungmei S.K. Marak. All authors read and approved the final manuscript.

## DATA AVAILABILITY

The data supporting the findings of this study are provided in the manuscript and Supplementary Tables S1–S6. Table 1 lists the GenBank accession numbers for the internal transcribed spacer sequences of all 17 isolates.

