## Supplementary Tables S1-S6, Supplementary Fig. S1 and S2 for "Manogepix exhibits potent in vitro activity against *Cladophialophora bantiana*, a leading cause of primary cerebral phaeohyphomycosis"

### Supplementary Table S1. Individual MICs and MECs for all 17 isolates.

| **a. Minimum inhibitory concentrations (MICs)** | | | | | | | | | | | |
| --- | --- | --- | --- | --- | --- | --- | --- | --- | --- | --- | --- |
| **Code** | **OLO** | **PSC** | | **VRC** | **ITR** | | **ISA** | | **AmB** | **5-FC** | |
| CPPNIMHANS-01 | 2 | 0.016 | | 1 | 0.5 | | 0.5 | | 0.5 | 0.125 | |
| CPPNIMHANS-02 | ≥8 | 0.016 | | 0.25 | 1 | | 0.5 | | 0.5 | 0.5 | |
| CPPNIMHANS-03 | ≥8 | 0.06 | | 2 | 0.5 | | 0.5 | | 1 | 0.25 | |
| CPPNIMHANS-04 | ≥8 | 0.03 | | 1 | 1 | | 1 | | 2 | 1 | |
| CPPNIMHANS-05 | ≥8 | 0.016 | | 1 | 1 | | 2 | | 0.5 | 0.5 | |
| CPPNIMHANS-06 | ≥8 | 0.016 | | 0.5 | 0.25 | | 0.5 | | 1 | 0.5 | |
| CPPNIMS-01 | ≥8 | 0.016 | | 1 | 0.5 | | 1 | | 0.5 | 0.125 | |
| CPPNIMS-02 | ≥8 | 0.06 | | 0.5 | 0.5 | | 0.5 | | 1 | 1 | |
| CPPNIMS-03 | 2 | 0.03 | | 0.25 | 1 | | 0.5 | | 0.5 | 1 | |
| CPPNIMS-04 | 2 | 0.06 | | 0.5 | 1 | | 0.5 | | 1 | 0.5 | |
| CPRAIIMSBBSR-01 | ≥8 | 0.03 | | 1 | 1 | | 1 | | 1 | 0.5 | |
| CPRAIIMSBBSR-02 | ≥8 | 0.016 | | 0.5 | 1 | | 0.5 | | 1 | 0.5 | |
| CPRAIIMSBBSR-03 | ≥8 | 0.06 | | 0.25 | 1 | | 0.25 | | 0.5 | 0.5 | |
| CPRAIIMSBBSR-04 | ≥8 | 0.016 | | 0.5 | 0.5 | | 0.5 | | 0.5 | 0.25 | |
| CPPHIND-03 | ≥8 | 0.016 | | 1 | 0.5 | | 0.5 | | 1 | 0.125 | |
| CPRSGPGI-01 | ≥8 | 0.016 | | 0.25 | 0.5 | | 1 | | 0.5 | 0.5 | |
| CPPAIIMSJDH | ≥8 | 0.016 | | 2 | 1 | | 0.5 | | 2 | 0.5 | |
| **b. Minimum effective concentrations (MECs)** | | | | | | | | | | | |
| **Code** | **MGX** | | **IBX** | | | **CAS** | | **MFG** | | | **AFG** |
| CPPNIMHANS-01 | 0.03 | | 1 | | | 8 | | 4 | | | 4 |
| CPPNIMHANS-02 | 0.016 | | 2 | | | 4 | | 4 | | | 4 |
| CPPNIMHANS-03 | 0.016 | | 1 | | | 4 | | 4 | | | 4 |
| CPPNIMHANS-04 | 0.03 | | 1 | | | 8 | | 4 | | | 8 |
| CPPNIMHANS-05 | 0.03 | | 2 | | | 8 | | 4 | | | 4 |
| CPPNIMHANS-06 | ≤0.002 | | 1 | | | 8 | | 8 | | | 4 |
| CPPNIMS-01 | 0.03 | | 2 | | | 8 | | 8 | | | 8 |
| CPPNIMS-02 | 0.016 | | 2 | | | 4 | | 8 | | | 4 |
| CPPNIMS-03 | 0.06 | | 2 | | | 8 | | 4 | | | 4 |
| CPPNIMS-04 | 0.06 | | 1 | | | 4 | | 4 | | | 4 |
| CPRAIIMSBBSR-01 | 0.03 | | 2 | | | 8 | | 4 | | | 8 |
| CPRAIIMSBBSR-02 | 0.016 | | 2 | | | 8 | | 4 | | | 4 |
| CPRAIIMSBBSR-03 | 0.03 | | 2 | | | 8 | | 4 | | | 8 |
| CPRAIIMSBBSR-04 | 0.06 | | 1 | | | 4 | | 4 | | | 8 |
| CPPHIND-03 | 0.004 | | 2 | | | 8 | | 8 | | | 8 |
| CPRSGPGI-01 | 0.004 | | 2 | | | 8 | | 4 | | | 4 |
| CPPAIIMSJDH | ≤0.002 | | 2 | | | 8 | | 4 | | | 8 |

MIC agents: OLO, olorofim. PSC, posaconazole. VRC, voriconazole. ITR, itraconazole. ISA, isavuconazole. AmB, amphotericin B. 5-FC, flucytosine.

MEC agents: MGX, manogepix. IBX, ibrexafungerp. CAS, caspofungin. MFG, micafungin. AFG, anidulafungin.

All concentrations are in µg/mL. Each row represents one *C. bantiana* isolate. The two panels list isolates in the same order.

All 204 endpoints were recorded. Fourteen OLO MICs were ≥8 µg/mL and two MGX MECs were ≤0.002 µg/mL. Values of 8 without an inequality sign are shown as recorded.

**Supplementary Table S2. Frequencies of reported concentration categories.**

| **Agent** | **Endpoint** | **µg/mL** | **Count** | **%** | **95% CI (%)** | **Cumulative *n*** |
| --- | --- | --- | --- | --- | --- | --- |
| Olorofim | MIC | 2 | 3 | 17.6 | 3.8–43.4 | 3 |
|  | MIC | ≥8 | 14 | 82.4 | 56.6–96.2 | 17 |
| Posaconazole | MIC | 0.016 | 10 | 58.8 | 32.9–81.6 | 10 |
|  | MIC | 0.03 | 3 | 17.6 | 3.8–43.4 | 13 |
|  | MIC | 0.06 | 4 | 23.5 | 6.8–49.9 | 17 |
| Voriconazole | MIC | 0.25 | 4 | 23.5 | 6.8–49.9 | 4 |
|  | MIC | 0.5 | 5 | 29.4 | 10.3–56.0 | 9 |
|  | MIC | 1 | 6 | 35.3 | 14.2–61.7 | 15 |
|  | MIC | 2 | 2 | 11.8 | 1.5–36.4 | 17 |
| Itraconazole | MIC | 0.25 | 1 | 5.9 | 0.1–28.7 | 1 |
|  | MIC | 0.5 | 7 | 41.2 | 18.4–67.1 | 8 |
|  | MIC | 1 | 9 | 52.9 | 27.8–77.0 | 17 |
| Isavuconazole | MIC | 0.25 | 1 | 5.9 | 0.1–28.7 | 1 |
|  | MIC | 0.5 | 11 | 64.7 | 38.3–85.8 | 12 |
|  | MIC | 1 | 4 | 23.5 | 6.8–49.9 | 16 |
|  | MIC | 2 | 1 | 5.9 | 0.1–28.7 | 17 |
| Amphotericin B | MIC | 0.5 | 8 | 47.1 | 23.0–72.2 | 8 |
|  | MIC | 1 | 7 | 41.2 | 18.4–67.1 | 15 |
|  | MIC | 2 | 2 | 11.8 | 1.5–36.4 | 17 |
| Flucytosine | MIC | 0.125 | 3 | 17.6 | 3.8–43.4 | 3 |
|  | MIC | 0.25 | 2 | 11.8 | 1.5–36.4 | 5 |
|  | MIC | 0.5 | 9 | 52.9 | 27.8–77.0 | 14 |
|  | MIC | 1 | 3 | 17.6 | 3.8–43.4 | 17 |
| Manogepix | MEC | ≤0.002 | 2 | 11.8 | 1.5–36.4 | 2 |
|  | MEC | 0.004 | 2 | 11.8 | 1.5–36.4 | 4 |
|  | MEC | 0.016 | 4 | 23.5 | 6.8–49.9 | 8 |
|  | MEC | 0.03 | 6 | 35.3 | 14.2–61.7 | 14 |
|  | MEC | 0.06 | 3 | 17.6 | 3.8–43.4 | 17 |
| Ibrexafungerp | MEC | 1 | 6 | 35.3 | 14.2–61.7 | 6 |
|  | MEC | 2 | 11 | 64.7 | 38.3–85.8 | 17 |
| Caspofungin | MEC | 4 | 5 | 29.4 | 10.3–56.0 | 5 |
|  | MEC | 8 | 12 | 70.6 | 44.0–89.7 | 17 |
| Micafungin | MEC | 4 | 13 | 76.5 | 50.1–93.2 | 13 |
|  | MEC | 8 | 4 | 23.5 | 6.8–49.9 | 17 |
| Anidulafungin | MEC | 4 | 10 | 58.8 | 32.9–81.6 | 10 |
|  | MEC | 8 | 7 | 41.2 | 18.4–67.1 | 17 |

MIC, minimum inhibitory concentration. MEC, minimum effective concentration. CI, confidence interval. The intervals are two-sided, pointwise Clopper–Pearson intervals for the proportion in each category.

Each agent has 17 observations. Only categories with at least one observation are listed. Percentages may not sum to 100% because of rounding.

Cumulative counts follow the ordered categories. The final olorofim row includes 14 MICs reported as ≥8 µg/mL. Their exact values are unknown. The ninth and sixteenth observations define the 50^th^ and 90^th^ percentiles, respectively.

#### Supplementary Table S3. Within-isolate differences in twofold dilution steps.

| **Focal agent** | **Comparator** | **Lower** | **Tied** | **Higher** | **Median Δ** | **95% CI** |
| --- | --- | --- | --- | --- | --- | --- |
| Olorofim | Posaconazole | 0 | 0 | 17 | ≥9 | 7 to ∞ |
| Olorofim | Voriconazole | 0 | 0 | 17 | ≥3 | 3 to ∞ |
| Olorofim | Itraconazole | 0 | 0 | 17 | ≥3 | 3 to ∞ |
| Olorofim | Isavuconazole | 0 | 0 | 17 | ≥4 | 3 to ∞ |
| Olorofim | Amphotericin B | 0 | 0 | 17 | ≥3 | 2 to ∞ |
| Olorofim | Flucytosine | 0 | 0 | 17 | ≥4 | 4 to ∞ |
| Manogepix | Ibrexafungerp | 17 | 0 | 0 | −6 | −7 to −5 |
| Manogepix | Caspofungin | 17 | 0 | 0 | −8 | −9 to −8 |
| Manogepix | Micafungin | 17 | 0 | 0 | −8 | −9 to −7 |
| Manogepix | Anidulafungin | 17 | 0 | 0 | −8 | −8 to −7 |
| Ibrexafungerp | Caspofungin | 17 | 0 | 0 | −2 | −2 to −2 |
| Ibrexafungerp | Micafungin | 17 | 0 | 0 | −2 | −2 to −1 |
| Ibrexafungerp | Anidulafungin | 17 | 0 | 0 | −2 | −2 to −1 |

Lower, tied and higher indicate the numbers of isolates for which the focal agent’s endpoint was below, equal to or above the comparator’s endpoint, respectively (n = 17 per row). The difference (Δ) is the focal agent’s dilution step minus the comparator’s step. Rows 1–6 compare MICs and rows 7–13 compare MECs.

Medians and pointwise 95% confidence intervals (CIs) are based on paired differences. For olorofim, ≥ indicates a lower bound on the sample median and ∞ indicates that no finite upper confidence limit could be determined.

All 17 differences had the same sign in each comparison (100%, exact pointwise 95% CI 80.5–100%). Each two-sided exact sign test gave P = 1.53 × 10^−5^ and Holm-adjusted P = 1.98 × 10^−4^ across the 13 comparisons.

**Supplementary Table S4. Exploratory rank correlations.**

| **Agent A** | **Agent B** | **A / B** | **Spearman ρ** | **Exact *P*** | **BH-adjusted *P*** |
| --- | --- | --- | --- | --- | --- |
| Olorofim | Posaconazole | MIC / MIC | −0.214 | 0.4926 | 0.8977 |
| Olorofim | Voriconazole | MIC / MIC | 0.164 | 0.6647 | 0.9144 |
| Olorofim | Itraconazole | MIC / MIC | −0.142 | 0.9471 | 1.0000 |
| Olorofim | Isavuconazole | MIC / MIC | 0.223 | 0.5000 | 0.8977 |
| Olorofim | Amphotericin B | MIC / MIC | 0.208 | 0.6706 | 0.9144 |
| Olorofim | Flucytosine | MIC / MIC | −0.034 | 1.0000 | 1.0000 |
| Olorofim | Caspofungin | MIC / MEC | 0.040 | 1.0000 | 1.0000 |
| Olorofim | Micafungin | MIC / MEC | 0.257 | 0.5412 | 0.8977 |
| Olorofim | Anidulafungin | MIC / MEC | 0.387 | 0.2279 | 0.8977 |
| Manogepix | Posaconazole | MEC / MIC | 0.352 | 0.1665 | 0.8977 |
| Manogepix | Voriconazole | MEC / MIC | −0.167 | 0.5170 | 0.8977 |
| Manogepix | Itraconazole | MEC / MIC | 0.349 | 0.1704 | 0.8977 |
| Manogepix | Isavuconazole | MEC / MIC | 0.075 | 0.7798 | 0.9747 |
| Manogepix | Amphotericin B | MEC / MIC | −0.397 | 0.1166 | 0.8977 |
| Manogepix | Flucytosine | MEC / MIC | 0.059 | 0.8206 | 0.9847 |
| Manogepix | Caspofungin | MEC / MEC | −0.177 | 0.5184 | 0.8977 |
| Manogepix | Micafungin | MEC / MEC | −0.380 | 0.1723 | 0.8977 |
| Manogepix | Anidulafungin | MEC / MEC | 0.101 | 0.7100 | 0.9261 |
| Ibrexafungerp | Posaconazole | MEC / MIC | −0.156 | 0.5685 | 0.8977 |
| Ibrexafungerp | Voriconazole | MEC / MIC | −0.223 | 0.4342 | 0.8977 |
| Ibrexafungerp | Itraconazole | MEC / MIC | 0.340 | 0.2330 | 0.8977 |
| Ibrexafungerp | Isavuconazole | MEC / MIC | 0.133 | 0.6694 | 0.9144 |
| Ibrexafungerp | Amphotericin B | MEC / MIC | −0.207 | 0.5351 | 0.8977 |
| Ibrexafungerp | Flucytosine | MEC / MIC | 0.192 | 0.4746 | 0.8977 |
| Ibrexafungerp | Caspofungin | MEC / MEC | 0.334 | 0.2801 | 0.8977 |
| Ibrexafungerp | Micafungin | MEC / MEC | 0.119 | 1.0000 | 1.0000 |
| Ibrexafungerp | Anidulafungin | MEC / MEC | 0.118 | 1.0000 | 1.0000 |
| Olorofim | Manogepix | MIC / MEC | −0.537 | 0.0397 | 0.8977 |
| Olorofim | Ibrexafungerp | MIC / MEC | 0.304 | 0.5147 | 0.8977 |
| Manogepix | Ibrexafungerp | MEC / MEC | −0.234 | 0.3806 | 0.8977 |

MIC, minimum inhibitory concentration. MEC, minimum effective concentration. BH, Benjamini–Hochberg. Ties received average ranks. Exact two-sided P values are the proportions of permutations with ρ at least as large as the observed ρ, conditional on category counts.

Each pair includes at least one of olorofim, manogepix or ibrexafungerp. The endpoint types are shown in the same order as the agents. All correlations use the same 17 isolates.

None of the 30 correlations met the 5% false discovery rate criterion. For olorofim and manogepix, 27 of 680 distinct rearrangements were at least as extreme as observed. Ties and censoring limit resolution. These associations cannot establish cross-resistance.

**Supplementary Table S5. Percentiles after excluding each collection site.**

| **a. MIC₅₀/MIC₉₀ (µg/mL)** | | | | | | | | | | | | | |
| --- | --- | --- | --- | --- | --- | --- | --- | --- | --- | --- | --- | --- | --- |
| **Site omitted** | ***n*** | | **OLO** | | **PSC** | | **VRC** | **ITR** | **ISA** | | **AmB** | **5-FC** | |
| None | 17 | | ≥8/≥8 | | 0.016/0.06 | | 0.5/2 | 1/1 | 0.5/1 | | 1/2 | 0.5/1 | |
| Bengaluru | 11 | | ≥8/≥8 | | 0.016/0.06 | | 0.5/1 | 1/1 | 0.5/1 | | 1/1 | 0.5/1 | |
| Bhubaneswar | 13 | | ≥8/≥8 | | 0.016/0.06 | | 1/2 | 0.5/1 | 0.5/1 | | 1/2 | 0.5/1 | |
| Hyderabad | 13 | | ≥8/≥8 | | 0.016/0.06 | | 1/2 | 1/1 | 0.5/1 | | 1/2 | 0.5/0.5 | |
| Jodhpur | 16 | | ≥8/≥8 | | 0.016/0.06 | | 0.5/1 | 0.5/1 | 0.5/1 | | 0.5/1 | 0.5/1 | |
| Lucknow | 16 | | ≥8/≥8 | | 0.016/0.06 | | 0.5/2 | 1/1 | 0.5/1 | | 1/2 | 0.5/1 | |
| Mumbai | 16 | | ≥8/≥8 | | 0.016/0.06 | | 0.5/2 | 1/1 | 0.5/1 | | 0.5/2 | 0.5/1 | |
| **b. MEC₅₀/MEC₉₀ (µg/mL)** | | | | | | | | | | | | | |
| **Site omitted** | | ***n*** | | **MGX** | | **IBX** | | **CAS** | | **MFG** | | | **AFG** |
| None | | 17 | | 0.03/0.06 | | 2/2 | | 8/8 | | 4/8 | | | 4/8 |
| Bengaluru | | 11 | | 0.03/0.06 | | 2/2 | | 8/8 | | 4/8 | | | 8/8 |
| Bhubaneswar | | 13 | | 0.016/0.06 | | 2/2 | | 8/8 | | 4/8 | | | 4/8 |
| Hyderabad | | 13 | | 0.016/0.03 | | 2/2 | | 8/8 | | 4/8 | | | 4/8 |
| Jodhpur | | 16 | | 0.03/0.06 | | 2/2 | | 8/8 | | 4/8 | | | 4/8 |
| Lucknow | | 16 | | 0.03/0.06 | | 2/2 | | 8/8 | | 4/8 | | | 4/8 |
| Mumbai | | 16 | | 0.03/0.06 | | 2/2 | | 8/8 | | 4/8 | | | 4/8 |

Each row excludes the isolates collected at one centre and retains all others. All susceptibility testing took place at NIMHANS, including testing of the isolates contributed by other sites. This analysis examines how the composition of the collection affects the percentiles.

**MIC agents:** OLO, olorofim. PSC, posaconazole. VRC, voriconazole. ITR, itraconazole. ISA, isavuconazole. AmB, amphotericin B. 5-FC, flucytosine.

**MEC agents:** MGX, manogepix. IBX, ibrexafungerp. CAS, caspofungin. MFG, micafungin. AFG, anidulafungin.

Cities identify the collection sites listed in Supplementary Table S1. *n* is the number of retained isolates. The first and second values in each cell are the 50th and 90th percentiles, respectively. For each subset, the rank was the smallest integer greater than or equal to 0.50*n* or 0.90*n*.

**Effect on the three focal agents:** The olorofim MIC₅₀ and MIC₉₀ remained ≥8 µg/mL. Both ibrexafungerp percentiles remained 2 µg/mL. Omitting Hyderabad reduced the manogepix MEC₅₀ from 0.03 to 0.016 µg/mL and its MEC₉₀ from 0.06 to 0.03 µg/mL. Omitting Bhubaneswar reduced its MEC₅₀ to 0.016 µg/mL and left the MEC₉₀ unchanged.

**Supplementary Table S6. Sensitivity to censoring at the assay limits.**

| **a. Geometric means of the two drugs with censored results** | | | | | | | | | |
| --- | --- | --- | --- | --- | --- | --- | --- | --- | --- |
| **Agent** | **Endpoint** | **Limit** | ***n* at limit** | | **GM bound** | | **Scenario value** | | **Scenario GM** |
| Olorofim | MIC | ≥8 | 14 | | ≥6.26 | | 16 | | 11.1 |
| Manogepix | MEC | ≤0.002 | 2 | | ≤0.0168 | | 0.001 | | 0.0155 |
| **b. Median paired differences involving a censored agent** | | | | | | | | | |
| **Focal agent** | **Comparator** | **Endpoint** | | **Primary Δ** | | **At limits** | | **One step beyond** | |
| Olorofim | Posaconazole | MIC | | ≥9 | | 9 | | 10 | |
| Olorofim | Voriconazole | MIC | | ≥3 | | 3 | | 4 | |
| Olorofim | Itraconazole | MIC | | ≥3 | | 3 | | 4 | |
| Olorofim | Isavuconazole | MIC | | ≥4 | | 4 | | 5 | |
| Olorofim | Amphotericin B | MIC | | ≥3 | | 3 | | 4 | |
| Olorofim | Flucytosine | MIC | | ≥4 | | 4 | | 5 | |
| Manogepix | Ibrexafungerp | MEC | | −6 | | −6 | | −6 | |
| Manogepix | Caspofungin | MEC | | −8 | | −8 | | −8 | |
| Manogepix | Micafungin | MEC | | −8 | | −8 | | −8 | |
| Manogepix | Anidulafungin | MEC | | −8 | | −8 | | −8 | |

Concentrations are in µg/mL. GM, geometric mean. MIC, minimum inhibitory concentration. MEC, minimum effective concentration. Replacing each ≥8 by 8 yields a lower bound. Replacing each ≤0.002 by 0.002 yields an upper bound. The scenario sets all values in the indicated category to the stated hypothetical value.

Δ is the median of the 17 differences in nominal twofold dilution steps, calculated as focal agent minus comparator. The primary column uses interval bounds. The next two columns use the numerical substitutions described above. The three ibrexafungerp–echinocandin pairs have no censored values and are therefore omitted.

**Effect on the paired comparisons**: Moving the olorofim observations from 8 to 16 µg/mL increased each estimated median difference by one step. The manogepix median differences remained unchanged when the two lowest results moved from 0.002 to 0.001 µg/mL. No paired difference changed sign.

The data provide no finite upper bound for the median olorofim difference. The alternative scenario illustrates sensitivity to that uncertainty and cannot identify the true value.

### Supplementary Fig. S1. Individual antifungal profiles

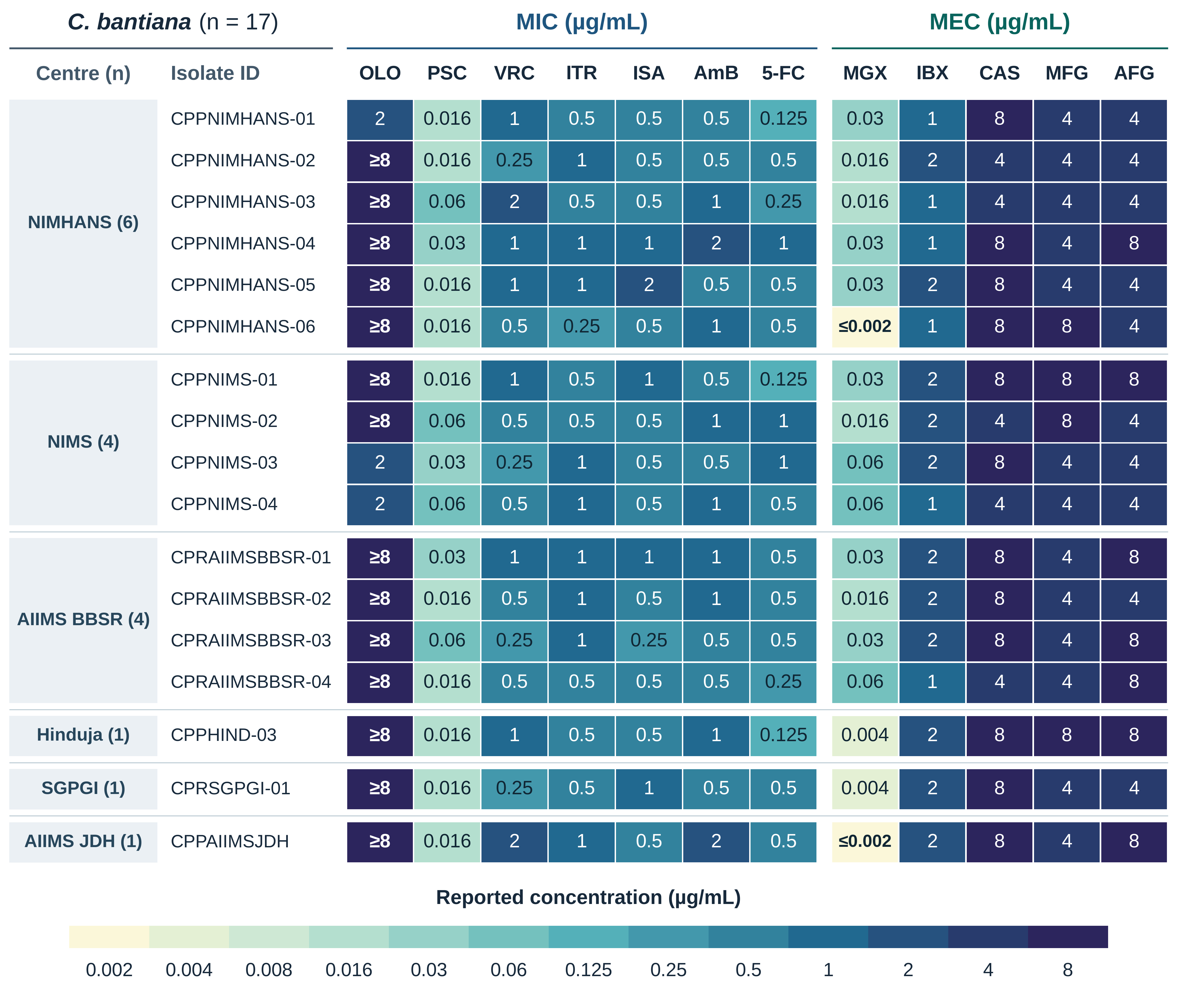

Concentrations by isolate and collection centre. Each row represents one *C. bantiana* isolate. Centre labels indicate the collection site and the number of isolates contributed. All susceptibility testing was performed at NIMHANS, Bengaluru.

The left block shows minimum inhibitory concentrations (MICs) and the right block shows minimum effective concentrations (MECs). Darker shades indicate higher concentrations. For censored observations, the fill uses the assay limit and the cell label retains the inequality.

**Collection centers:** AIIMS, All India Institute of Medical Sciences; NIMHANS, National Institute of Mental Health and Neuro Sciences; NIMS, Nizam’s Institute of Medical Sciences; SGPGIMS, Sanjay Gandhi Postgraduate Institute of Medical Sciences

**MIC agents:** OLO, olorofim. PSC, posaconazole. VRC, voriconazole. ITR, itraconazole. ISA, isavuconazole. AmB, amphotericin B. 5-FC, flucytosine.

**MEC agents:** MGX, manogepix. IBX, ibrexafungerp. CAS, caspofungin. MFG, micafungin. AFG, anidulafungin.

### Supplementary Fig. S2. Antifungal rank correlations

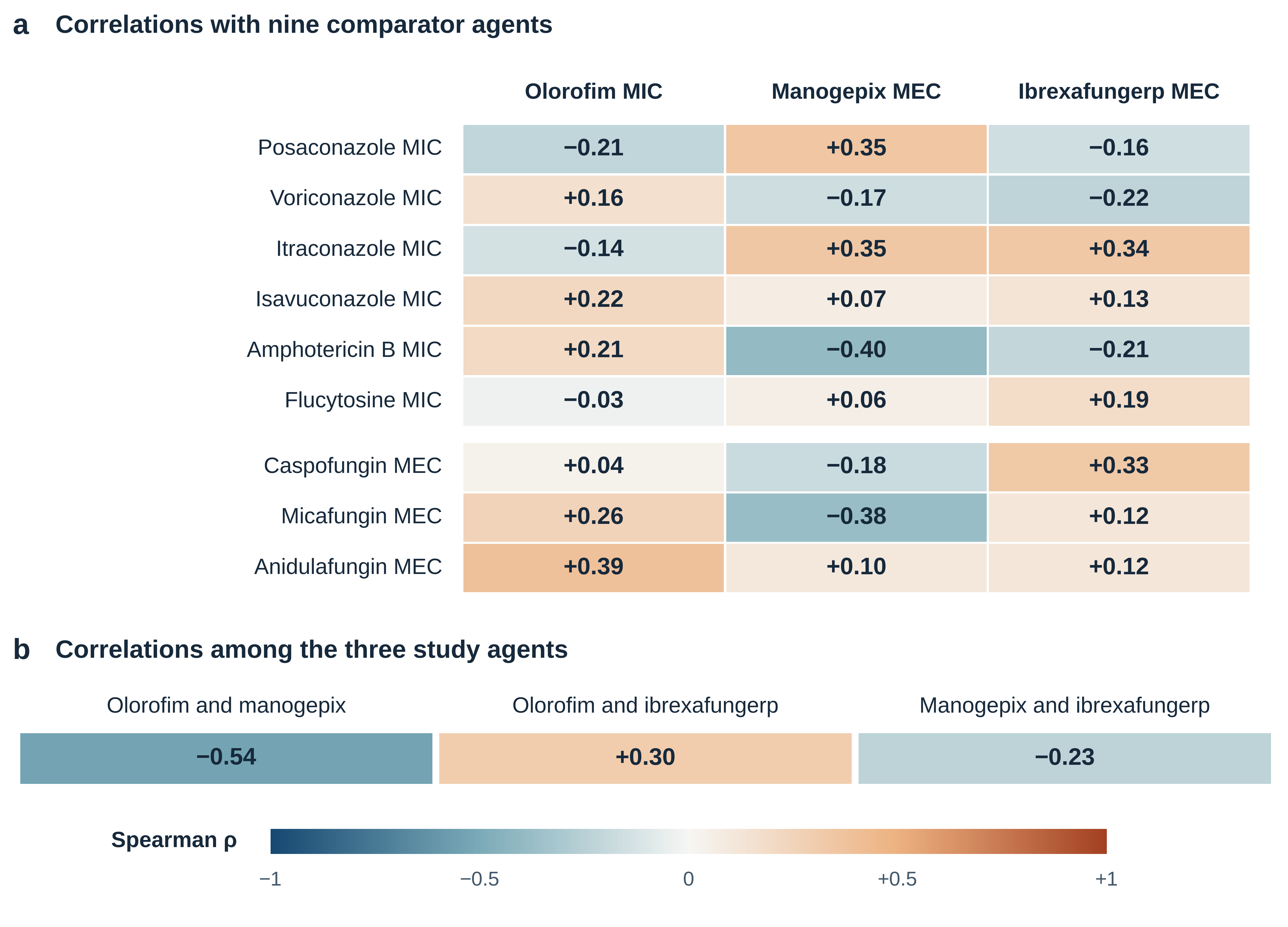

#### Associations between recorded MIC and MEC categories. a, Spearman rank correlations between the three study agents and nine comparators. The upper six rows represent comparator MICs and the lower three represent comparator MECs. b, The three pairwise correlations among olorofim, manogepix and ibrexafungerp. Each coefficient uses the same 17 *C. bantiana* isolates. Blue indicates a negative association and orange a positive association. The shared scale spans −1 to +1.

Tied observations, including results at the same assay limit, received average ranks. Two-sided exact permutation tests evaluated the absolute correlation. The largest absolute association was between olorofim MIC and manogepix MEC (ρ = −0.537, unadjusted *P* = 0.0397, Benjamini–Hochberg-adjusted *P* = 0.898). None of the 30 associations met the 5% false discovery rate criterion.

These correlations describe how recorded endpoints varied together across isolates. They cannot establish cross-resistance or equivalence between MIC and MEC measurements.
